# Neuronal diacylglycerol signaling limits the reversibility of *C. elegans* quiescence

**DOI:** 10.64898/2026.12.14.773895

**Authors:** Kevin Wickham, Andrew Murley, Ho Yin Lai, Jenni Durieux, Naomi R. Genuth, Kielen Zuurbier, Larry Joe, Harry Liu, Andrew Dillin

## Abstract

Quiescent cells suspend proliferation while preserving the capacity to re-enter the cell cycle. Re-entry is regulated within the quiescent cell and by its local niche, but how it is coordinated across tissues is less clear. In *Caenorhabditis elegans*, nutrient deprivation arrests development at the first larval stage for weeks, and cell divisions resume synchronously upon re-feeding. This capacity to resume development declines as arrest is prolonged and is further compromised without IRE-1/XBP-1, which are required after re-feeding to resolve lysosomal damage accumulated during arrest. Here we show that exit from quiescence is organismally coordinated by neuronal signaling through phospholipase Cβ4 (EGL-8), diacylglycerol (DAG), and the effectors UNC-13 and PKC-1. Elevated DAG signaling promotes terminal L1 arrest, whereas loss of *egl-8* rescues *ire-1* PTLA independently of macroautophagy. Loss of *egl-8* also permits a reduction in lysosomal membrane damage after re-feeding in the absence of IRE-1. Therefore, the nervous system acts as a determinant of quiescent cell re-entry through inter-tissue communication.

## Introduction

Many adult somatic stem cells spend most of their lives out of the cell cycle in a quiescent state, re-entering the cell cycle only intermittently as tissue demand requires.^1^ Aging and age-associated disease compromise the reactivation of these cells, contributing to declining tissue function and organismal homeostasis.^2,3^ The mechanisms governing functional quiescence have largely focused on properties intrinsic to the quiescent cell or on signals from its local niche.^4,5^ However, less is known about how reactivation of quiescent cells is coordinated across the cell and tissue types of a whole animal, and what preserves proliferative capacity when quiescence is prolonged.

Quiescent cells and their niches exist within an organism that continuously senses changes in its external environment and internal physiology. Neurons are well positioned to detect such changes, integrate them, and signal rapidly to tissues throughout the animal, providing a route through which quiescent-cell behavior can be coupled to the sensory and nutritional state of the animal. Consistent with this idea, neuronal input regulates quiescent stem cells in mammals. GABAergic signaling maintains adult neural stem cells in a quiescent state in the hippocampus, and sympathetic innervation of the bone-marrow niche preserves hematopoietic stem-cell function with age.^6,7,8^ In both cases, neuronal input is required to maintain quiescence and preserve the function of the cells it acts on. Whether neuronal signaling can instead limit the capacity of quiescent cells to re-enter the cell cycle, and whether it contributes to the progressive loss of that capacity during prolonged arrest, remains to be determined.

In *Caenorhabditis elegans*, larvae that hatch in the absence of food arrest postembryonic development at the first larval stage and can remain arrested for several weeks.^9^ Reduced insulin-like signaling activates DAF-16/FOXO, which upregulates the cyclin-dependent kinase inhibitor CKI-1, arresting postembryonic cell divisions.^9,10,11^ In the arrested larva, somatic blast cells and germline precursors retain developmental potential while the surrounding tissues are differentiated and functional.^12^ The nervous system in particular is differentiated and active throughout arrest, positioning it to influence cells that remain quiescent.^13^ When nutrients become available, these quiescent cell populations re-enter the cell cycle synchronously and resume a coordinated development program mirroring animals that were never arrested.^9^ This capacity declines as arrest is prolonged, and eventually the arrest becomes irreversible, a phenomenon termed progressive terminal L1 arrest (PTLA).^14,15^

Loss of the endoplasmic reticulum stress sensor IRE-1 or its downstream transcription factor XBP-1 accelerates PTLA. These mutants survive prolonged starvation and feed normally when food is provided but fail to resume development after much shorter periods of arrest than wild-type animals.^14^ Our previous work identified lysosomal homeostasis as one determinant of recovery from prolonged arrest.^15^ A forward genetic screen for suppressors of *ire-1* PTLA recovered multiple components of the macroautophagy pathway, which during prolonged arrest delivers protein aggregates to lysosomes and contributes to lysosomal damage.^15^ After re-feeding, IRE-1 and XBP-1 are required to resolve this damage, restore functional lysosomes, and reactivate mTORC1, whose activity is low in quiescent cells and must increase to support anabolic growth.^15,16^ The same features appear in quiescent mammalian cells, where protein aggregates accumulate within lysosomes, macroautophagy contributes to lysosomal damage, and the capacity for reactivation declines the longer cells remain quiescent.^15^

Other suppressors recovered in the same screen were not components of the macroautophagic pathway. Among these was *egl-8*, the *C. elegans* ortholog of mammalian phospholipase Cβ4, whose characterized functions are largely neuronal.^17^ EGL-8 hydrolyzes phosphatidylinositol 4,5-bisphosphate (PIP₂) to generate diacylglycerol (DAG) and inositol trisphosphate (IP₃).^18^ We find that EGL-8 limits developmental recovery through DAG rather than IP₃, that elevating DAG signaling itself is sufficient to accelerate arrest, and that EGL-8 acts through the DAG effectors PKC-1 and UNC-13, both with established roles in neurotransmitter signaling. Consistent with a neuronal origin for this signal, re-expression of *egl-8* in neurons is sufficient to reinstate developmental failure in *ire-1;egl-8* mutants. This pathway is separable from macroautophagy, yet loss of *egl-8* in *ire-1* mutants permits a reduction in lysosomal membrane damage after re-feeding. A canonical neurotransmitter signaling pathway therefore determines whether quiescent cells retain the capacity to re-enter the cell cycle.

## Results

### Loss of *egl-8* suppresses PTLA in *ire-1* mutants

A forward genetic screen for suppressors of *ire-1* mutant induced PTLA identified mutations in several core macroautophagy genes.^15^ The same screen also recovered two independent nonsense mutations in *egl-8*, which encodes the *C. elegans* ortholog of mammalian phospholipase Cβ4 (Fig. 1A; Fig. S1A).

**Figure 1.**
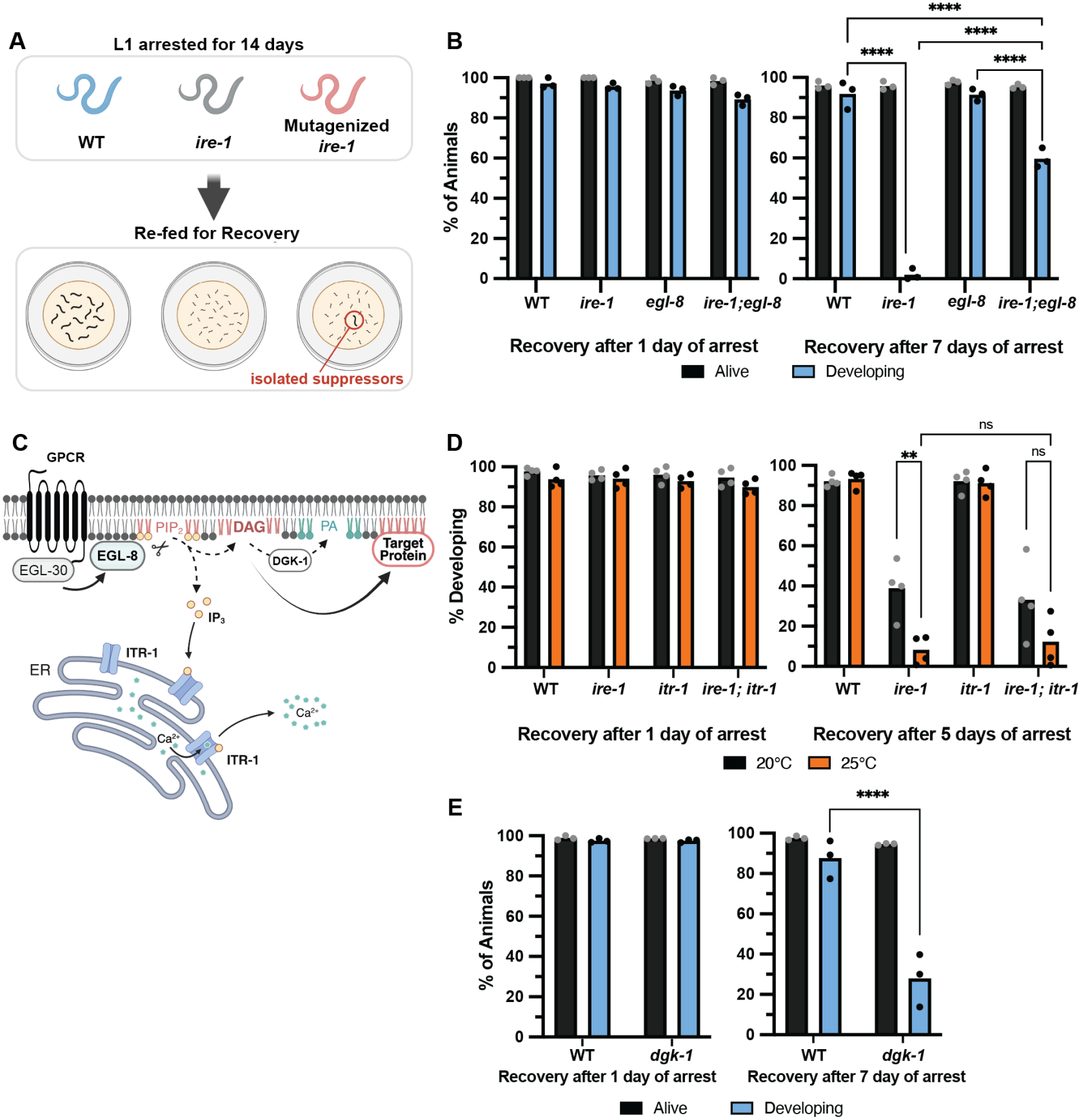
EGL-8 limits developmental recovery from prolonged L1 arrest through DAG rather than IP₃. (A) Schematic of the forward genetic screen for suppressors of *ire-1(zc14)* PTLA, performed as previously described.^15^ Created in BioRender. Wickham, K. (2026). https://BioRender.com/1ush1vm (B) Wild type, *ire-1(zc14)*, *egl-8(e2917)*, and *ire-1(zc14);egl-8(e2917)* animals were subjected to L1 arrest for 1 or 7 days, re-fed, and assessed for viability and development. (C) Schematic of EGL-8/PLCβ signaling. EGL-8 hydrolyzes PIP₂ to generate DAG and IP₃. DAG is converted to phosphatidic acid (PA) by DGK-1; IP₃ acts on the ER-localized receptor ITR-1 to release calcium. Created in BioRender. Wickham, K. (2026). https://BioRender.com/t3mc846 (D) Wild type, *ire-1(zc14)*, *itr-1(sa73)*, and *ire-1(zc14);itr-1(sa73)* animals were subjected to L1 arrest for 1 or 5 days at the permissive temperature of 20°C or the restrictive temperature of 25°C, re-fed, and assessed for development. (E) Wild type and *dgk-1(sy428)* animals were subjected to L1 arrest for 1 or 7 days, re-fed, and assessed for viability and development. For (B), (D), and (E), points represent individual biological replicates (n = 3– 4) and bars represent the mean. p values were calculated within each timepoint using Šídák’s multiple comparisons test following a two-way ANOVA. *p < 0.05, **p < 0.01, ***p < 0.001, ****p < 0.0001; ns, not significant.

Loss of *egl-8* substantially improved the recovery of *ire-1* mutants following prolonged starvation. Using the previously characterized allele *egl-8*(e2917),^19^ we found that after 1 day of arrest, animals of all genotypes remained viable and developed efficiently after re-feeding.^14^ After 7 days, most *ire-1* mutants remained alive but failed to develop, whereas a substantially greater proportion of *ire-1;egl-8* animals resumed development (Fig. 1B), as did *xbp-1;egl-8* animals (Fig. S1B). Suppression occurred without significant effect on survival, showing that loss of *egl-8* preserves reversible quiescence rather than improving tolerance of starvation.

### EGL-8 limits developmental recovery through DAG rather than IP₃ Signaling

EGL-8 hydrolyzes PIP₂ to generate DAG and IP₃, which act through separate downstream branches. DAG remains membrane-associated and engages its effectors there and is removed when DGK-1 catalyzes its conversion to phosphatidic acid (PA).^20^ IP₃ is released into the cytoplasm and acts on the ER-localized receptor ITR-1 to mobilize calcium (Fig. 1C).^21,22^ To determine which signaling output contributes to PTLA, we examined genetic perturbations predicted to alter each branch.

If loss of egl-8 improves recovery of *ire-*1 animals by reducing IP₃ signaling, then reducing ITR-1 function should have the same effect. We tested this using *itr-1(sa73)*, a temperature-sensitive reduction-of-function allele of the sole *C. elegans* IP₃ receptor, that is semipermissive at 20°C,^23,24,25^ and examined developmental recovery at both 20°C and 25°C. After 5 days of arrest *ire-1* mutants recovered less well at 25°C than at 20°C, and reduced ITR-1 function did not improve their recovery at either temperature, suggesting that reduced IP₃ signaling is not sufficient to rescue *ire-1* PTLA (Fig. 1D).

These results pointed instead to DAG signaling as the relevant EGL-8 output mediating PTLA. If loss of *egl-8* improves recovery by lowering DAG, then elevating DAG should promote PTLA. We examined *dgk-1(sy428)* mutants, in which the conversion of DAG to PA is compromised, a perturbation previously shown to elevate DAG-dependent signaling outputs.^17^ After 1 day of arrest, *dgk-1* animals developed as efficiently as wild type after re-feeding. After 7 days, development was strongly reduced in *dgk-1* mutants while wild-type animals recovered efficiently (Fig. 1E). Elevated DAG signaling is sufficient to accelerate PTLA in an otherwise wild-type background implicating DAG rather than IP₃ signaling as the output through which EGL-8 limits exit from quiescence.

### PMA, a DAG mimetic, accelerates the loss of reversible *C. elegans* quiescence

To test whether direct activation of DAG-responsive signaling is sufficient to promote irreversible quiescence, we treated arrested animals with phorbol 12-myristate 13-acetate (PMA), a phorbol ester that mimics DAG by activating C1-domain proteins.^21,26^

Sensitivity to PMA in wild-type animals depended on arrest duration. Wild-type animals recovered efficiently across a broad range of PMA concentrations after 1, 3, or 5 days of arrest. After 7 days, however, PMA produced a dose-dependent reduction in recovery (Fig. 2A).

**Figure 2.**
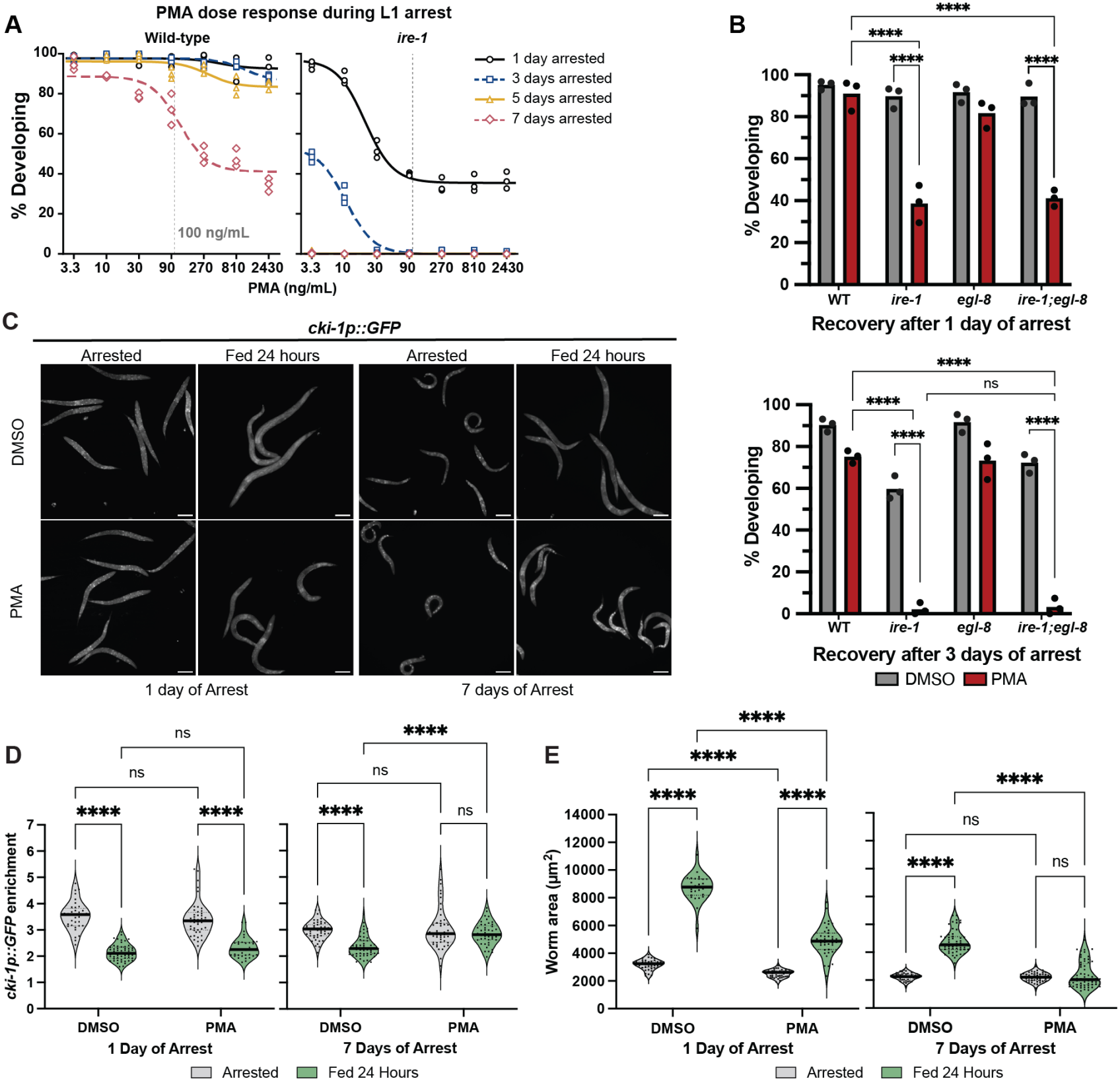
PMA accelerates the loss of developmental competence and prevents exit from the arrested state. (A) Wild type and *ire-1(zc14)* animals were subjected to L1 arrest for 1, 3, 5, or 7 days in the presence of the indicated concentrations of PMA, re-fed, and assessed for development. Points represent individual biological replicates; curves represent three-parameter sigmoidal dose-response fits (Hill slope constrained to 1) to log₃-transformed PMA concentrations, with EC_50_ values back-transformed base 3. Dashed lines indicate 100 ng/mL. (B) Wild type, *ire-1(zc14)*, *egl-8(md1971)*, and *ire-1(zc14);egl-8(md1971)* animals were subjected to L1 arrest for 1 or 3 days in the presence of 100 ng/mL PMA or DMSO vehicle, re-fed, and assessed for development. Points represent individual biological replicates (n = 3) and bars represent the mean. p values were calculated within each timepoint using Šídák’s multiple comparisons test following a two-way ANOVA. (C) Wild type animals expressing GFP driven by the CKI-1 promoter (*cki-1p*::GFP) were subjected to L1 arrest for 1 or 7 days in the presence of 100 ng/mL PMA or DMSO vehicle and imaged while arrested or after 24 hrs of feeding. Scale bars, 50 μm. (D) Quantification of *cki-1p*::GFP enrichment in animals treated as in (C). p values were calculated using Šídák’s multiple comparisons test following a two-way ANOVA. (E) Quantification of worm area in animals treated as in (C). p values were calculated using Šídák’s multiple comparisons test following a two-way ANOVA. *p < 0.05, **p < 0.01, ***p < 0.001, ****p < 0.0001; ns, not significant.

In contrast, *ire-1* mutants became sensitive to PMA much earlier. After only 1 day of arrest, increasing PMA concentrations produced the dose-dependent loss of recovery seen in wild-type animals only after 7 days, with development falling to approximately 35-40% at the highest concentrations tested. *ire-1* mutants were more sensitive after 1 day of arrest than wild-type animals were after 7 days, with EC₅₀ values of 20 ng/mL (95% CI 17-24) and 119 ng/mL (95% CI 78-185), respectively. Sensitivity increased further with prolonged arrest, and after 3 days PMA reduced the remaining recovery of *ire-1* mutants to nearly zero (EC₅₀ 10.4 ng/mL, 95% CI 8.9-12.1). By 5 and 7 days, *ire-1* mutants already recovered poorly in the absence of PMA, leaving little remaining developmental competence for PMA to reduce (Fig. 2A). Survival was unaffected by PMA across genotypes, concentrations, and arrest durations (Fig. S2A). *xbp-1* mutants became similarly sensitive by day 3 of arrest (Fig. S2B). Loss of IRE-1/XBP-1 signaling therefore sensitizes animals to activation of DAG-responsive proteins.

### PMA acts downstream of EGL-8

If DAG functions downstream of EGL-8 then its mimetic, PMA, should reverse the beneficial effect of *egl-8* loss-of-function in *ire-1* mutant animals. We therefore compared the effect of 100 ng/mL PMA in wild-type, *ire-1*, *egl-8*, and *ire-1;egl-8* animals. We used 100 ng/mL for all subsequent experiments because this dose produced an intermediate reduction in recovery in wild-type animals after 7 days while preserving substantial recovery after shorter periods of starvation (Fig. 2A). PMA had no significant effect on recovery in wild-type or *egl-8* animals after either 1 day or 3 days of arrest. After 1 day of arrest, however, PMA substantially reduced recovery in both *ire-1* and *ire-1;egl-8* animals. After 3 days, recovery was nearly abolished in both genotypes, with no significant difference between them (Fig. 2B). PMA-treated animals were still able to ingest food after re-feeding, arguing against a feeding defect as the cause of irreversible quiescence (Fig. S2C).

Loss of *egl-8* therefore does not protect *ire-1* mutants from direct activation of DAG-responsive signaling. PMA bypasses the requirement for EGL-8 and eliminates the recovery conferred by *egl-8* loss, consistent with EGL-8 acting upstream of DAG-responsive effectors to promote PTLA.

### PMA blocks exit from the arrested state after prolonged starvation

We next asked whether PMA-treated wild-type animals remained in an arrested developmental state after re-feeding. CKI-1 is a CIP/KIP-family cyclin-dependent kinase inhibitor required for the arrest of somatic blast-cell divisions during L1 starvation.^11^ Its transcription is induced during starvation in part through DAF-16/FOXO, and *cki-1* reporter expression declines after feeding as animals resume postembryonic development.^10,11^ Previous work has also shown that reactivation of blast-cell divisions is delayed following prolonged L1 arrest.^27^ We therefore used *cki-1p::GFP* enrichment, the ratio of bright reporter signal to background fluorescence within the same animal, together with body size, to monitor exit from the arrested state after re-feeding. Because reporter activity is concentrated in arrested blast cells, enrichment remains high while those cells stay arrested and falls as their signal declines toward background.

After 1 day of arrest, re-feeding reduced *cki-1p::GFP* enrichment to a similar extent in vehicle- and PMA-treated animals, and both groups increased in size, although PMA-treated animals grew less than controls (Fig. 2C-E). After 7 days of arrest, re-feeding again reduced *cki-1p::GFP* enrichment in vehicle-treated animals. In PMA-treated animals, however, enrichment did not significantly decrease and remained higher than in fed vehicle-treated controls (Fig. 2D). Consistent with this persistent arrested-state reporter, PMA-treated animals showed no significant increase in body size after re-feeding, whereas vehicle-treated animals grew substantially (Fig. 2E).

After prolonged arrest, PMA therefore prevents both the reduction in *cki-1p::GFP* enrichment and the postembryonic growth that normally accompany re-feeding. Together, these results indicate that elevated DAG-responsive signaling interferes with exit from quiescence rather than simply preventing food intake.

### PKC-1 and UNC-13 function downstream of EGL-8/DAG signaling

DAG signals through a conserved family of C1-domain effector proteins, including protein kinase Cs, Munc13 priming factors, chimaerins, and RasGRPs.^28^ Two of these effectors, PKC-1 and UNC-13, have well-characterized roles downstream of EGL-8 and are expressed prominently in the *C. elegans* nervous system. PKC-1 is a novel protein kinase C most similar to vertebrate PKCε and PKCη, while UNC-13 is the Munc13 ortholog required for vesicle priming. Both bind phorbol esters through their C1 domains and contribute to behavioral and synaptic responses to phorbol ester treatment^21,29^ (Fig. S3A). We therefore asked whether either is required for PMA-induced developmental failure.

After 1 day of arrest, PMA had little effect on recovery in wild-type, *pkc-1*, or *unc-13* mutant animals. After 7 days, however, PMA substantially reduced recovery in wild-type animals but had no significant effect in *pkc-1* or *unc-13* mutants (Fig. 3A). Both PKC-1 and UNC-13 therefore contribute to PMA-induced PTLA.

**Figure 3.**
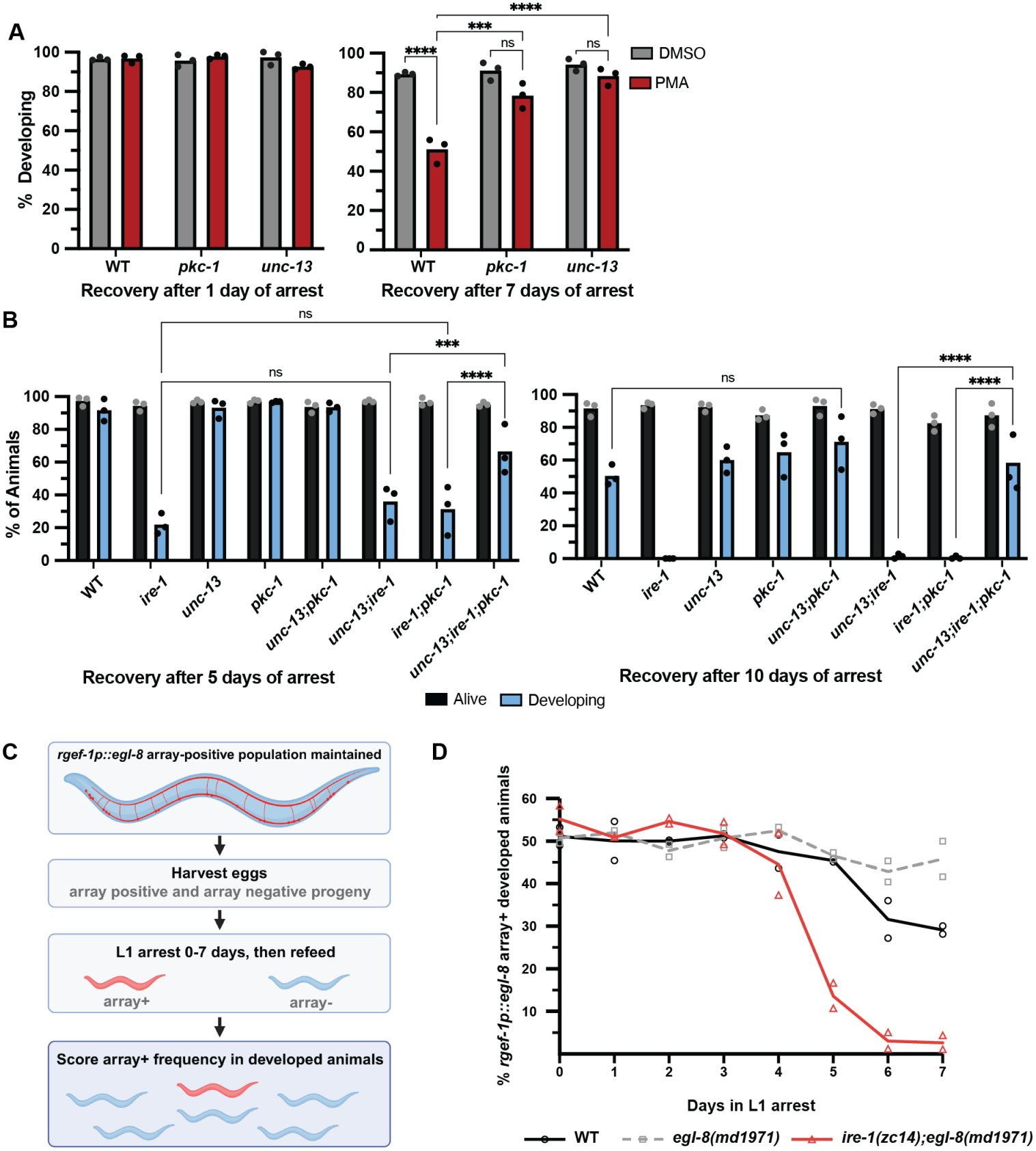
PKC-1 and UNC-13 act partially redundantly downstream of EGL-8, and neuronal EGL-8 promotes PTLA. (A) Wild type, *pkc-1(ok563)*, and *unc-13(s69)* animals were subjected to L1 arrest for 1 or 7 days in the presence of 100 ng/mL PMA or DMSO vehicle, re-fed, and assessed for development. (B) Wild type, *ire-1(zc14)*, *unc-13(s69)*, *pkc-1(ok563)*, *unc-13(s69);pkc-1(ok563)*, *unc-13(s69);ire-1(zc14)*, *ire-1(zc14);pkc-1(ok563)*, and *unc-13(s69);ire-1(zc14);pkc-1(ok563)* animals were subjected to L1 arrest for 5 or 10 days, re-fed, and assessed for viability and development. (C) Schematic of the mosaic array assay. Populations carrying an extrachromosomal array were maintained, eggs harvested, and array-positive and array-negative progeny subjected to L1 arrest together before re-feeding and scoring. Created in BioRender. Wickham, K. (2026). https://BioRender.com/qas4102 (D) Animals carrying *uthEx1111*, which expresses *egl-8* from the pan-neuronal *rgef-1* promoter, in wild-type, *egl-8(md1971)*, and *ire-1(zc14);egl-8(md1971)* backgrounds were subjected to L1 arrest for 0–7 days, re-fed, and the proportion of developed animals carrying the array was determined. Points represent individual biological replicates; lines represent the average of two biological replicates. For (A) and (B), points represent individual biological replicates (n = 3) and bars represent the mean. p values were calculated within each timepoint using Šídák’s multiple comparisons test following a two-way ANOVA. *p < 0.05, **p < 0.01, ***p < 0.001, ****p < 0.0001; ns, not significant.

Because PMA activates C1-domain effectors directly and bypasses EGL-8 (Fig. 2B), resistance to PMA alone does not indicate that PKC-1 and UNC-13 contribute to PTLA under endogenous signaling conditions. We therefore tested their requirement in *ire-1* mutants. Loss of either *pkc-1* or *unc-13* alone did not significantly improve recovery after 5 or 10 days of arrest. Combined loss of both, however, substantially improved recovery at both time points without reducing survival (Fig. 3B). PKC-1 and UNC-13 therefore act redundantly to promote PTLA. Both effectors also contributed to the heightened PMA sensitivity of *ire-1* mutants (Fig. S3B).

The requirement for PKC-1 and UNC-13 does not by itself identify how DAG signaling is communicated. UNC-13 participates in synaptic vesicle priming, while PKC-1 has been implicated in both neurotransmitter and dense-core vesicle secretion,^30,31^ where loss of *pkc-1* produces neuropeptide secretion defects similar to loss of unc-31.^29,32^ We therefore tested UNC-31, the *C. elegans* ortholog of CAPS, which is required for dense-core vesicle exocytosis but is largely dispensable for synaptic vesicle release.^32^ Loss of *unc-31* did not confer resistance to PMA, although *pkc-*1 mutants were resistant implicating synaptic vesicle release rather than UNC-31-dependent dense-core vesicle secretion as the relevant output of DAG signaling in this pathway (Fig. S3C).

### Neuronal EGL-8 is sufficient to promote PTLA

The neuronal expression of PKC-1 and UNC-13 suggested that the EGL-8/DAG pathway promoting PTLA may act through the nervous system. DGK-1, whose loss elevates DAG and impairs recovery (Fig. 1E) is also expressed in neurons.^20^ Because EGL-8 itself is expressed at intestinal junctions in addition to neurons,^17^ we asked whether neuronal EGL-8 was sufficient to promote PTLA.

We expressed *egl-8* from the pan-neuronal *rgef-1* promoter using an extrachromosomal array carrying *rgef-1p::egl-8::SL2::mCherry,* in which mCherry expression distinguishes array-positive animals. Because extrachromosomal arrays are inherited mosaically, each population contains array-positive and array-negative animals that share the same genetic background, arrest conditions, and re-feeding environment. We could therefore use this mosaic inheritance to perform an internal competition assay, asking whether animals carrying neuronal EGL-8 were selectively depleted from the population that successfully resumed development.

We introduced the *rgef-1p::egl-8* array into wild-type, *egl-8(md1971)*, and *ire-1(zc14);egl-8(md1971)* animals (Fig. 3C). Array-positive animals began at similar representation across all three backgrounds. After increasing periods of arrest, animals were re-fed and the fraction of developed animals carrying the array was quantified. In *egl-8(md1971)* mutants, in which the array is the only source of EGL-8, array representation remained stable through 7 days of arrest. In *ire-1(zc14);egl-8(md1971)* animals, however, array-positive animals became strongly depleted after prolonged arrest, with representation falling sharply after day 3 and approaching zero by day 7 (Fig. 3D). A more gradual decline was observed in the wild-type background, in which array-derived EGL-8 adds to endogenous expression.

Exogenous neuronal expression of EGL-8 is therefore sufficient to reduce developmental recovery after prolonged arrest in *ire-1(zc14);egl-8(md1971)* animals. Together with the requirement for PKC-1 and UNC-13, these findings support a model in which neuronal EGL-8/DAG signaling promotes PTLA through DAG-responsive neuronal outputs, including synaptic transmission.

### EGL-8/DAG signaling promotes PTLA independently of macroautophagy

During prolonged arrest, macroautophagic cargo, including protein aggregates, is delivered to lysosomes, where its accumulation contributes to lysosomal damage. This process limits exit from quiescence in both *C. elegans* and mammalian cell models.^15^ After re-feeding, IRE-1 is required to restore lysosomal function and allow developmental recovery to proceed. Mutations in *atg-3*, *atg-4.1*, *atg-9*, and *atg-18* suppress *ire-1* PTLA by reducing the delivery of deleterious cellular material to lysosomes.^15^ Because *egl-8* was recovered in the same suppressor screen as these macroautophagy genes, we considered whether EGL-8 acts in the same pathway. DAG signaling could regulate macroautophagy directly, promote lysosomal damage through another mechanism, or influence lysosomal recovery independently of IRE-1.

If DAG signaling promotes PTLA through macroautophagy, disrupting core macroautophagy genes would be expected to confer resistance to elevated DAG signaling. We therefore exposed *atg-9* and *atg-4.1* mutants to PMA after 5 days of arrest. Both macroautophagy mutants, like wild-type animals, remained sensitive to PMA-induced PTLA, whereas *pkc-1* mutants were resistant (Fig. 4A). DAG signaling is therefore unlikely to promote PTLA downstream of EGL-8 through the core macroautophagy pathway.

**Figure 4.**
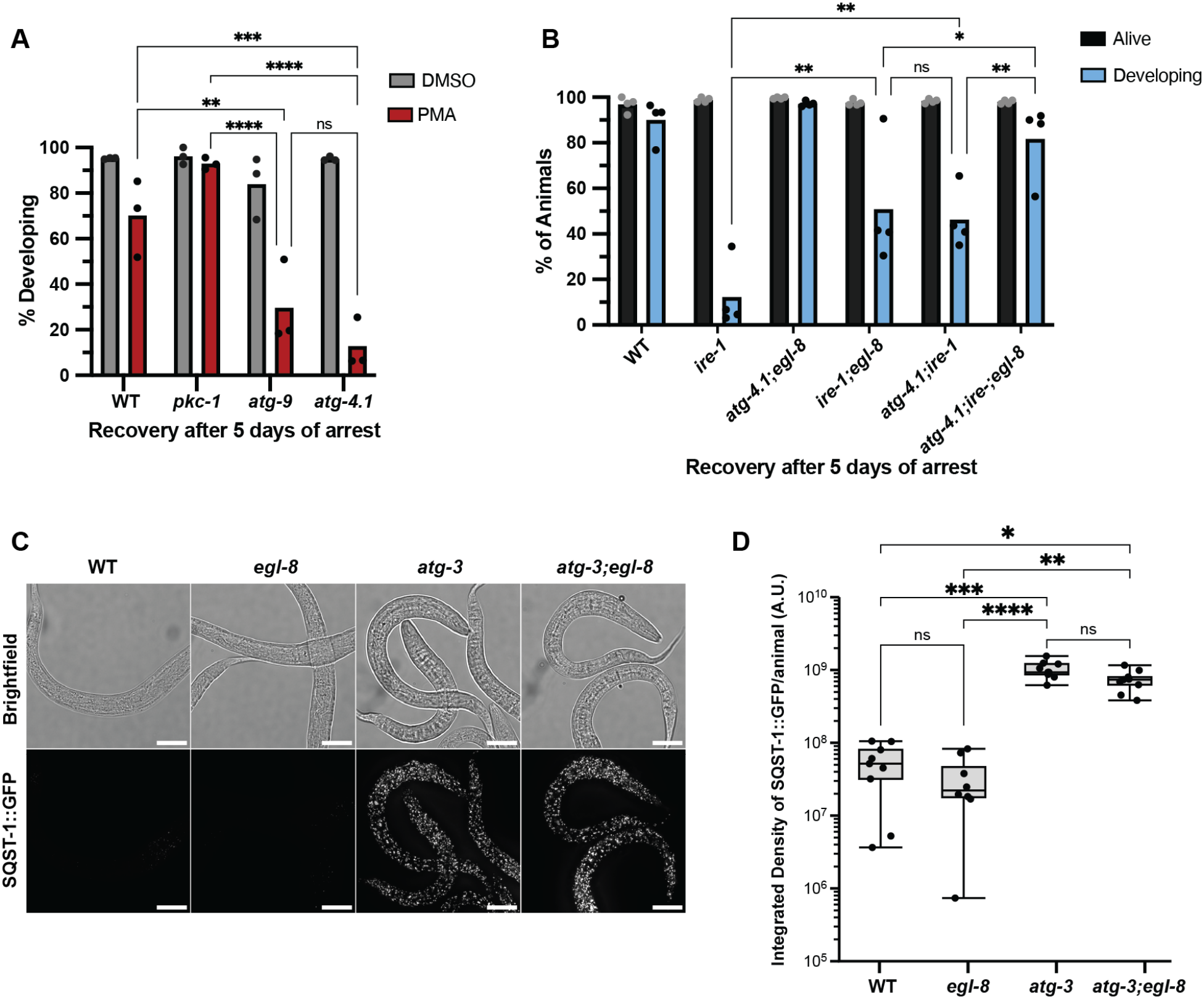
EGL-8/DAG signaling promotes PTLA independently of core macroautophagy. (A) Wild type, *atg-9(bp564)*, *atg-4.1(bp501)*, and *pkc-1(ok563)* animals were subjected to L1 arrest for 5 days in the presence of 100 ng/mL PMA or DMSO vehicle, re-fed, and assessed for development. Points represent individual biological replicates (n = 3) and bars represent the mean. p values were calculated within each timepoint using Šídák’s multiple comparisons test following a two-way ANOVA. (B) Wild type, *ire-1(zc14)*, *ire-1(zc14);egl-8(e2917)*, *ire-1(zc14);atg-4.1(bp501)*, and *ire-1(zc14);egl-8(e2917);atg-4.1(bp501)* animals were subjected to L1 arrest for 5 days, re-fed, and assessed for viability and development. Points represent individual biological replicates (n = 3) and bars represent the mean. p values were calculated using Tukey’s multiple comparisons test following a two-way ANOVA. (C) Wild type, *egl-8(e2917)*, *atg-3(bp412)*, and *atg-3(bp412);egl-8(e2917)* animals expressing SQST-1::GFP were subjected to L1 arrest for 1 day and imaged. Scale bars, 10 μm. (D) Quantification of SQST-1::GFP integrated density per animal in animals treated as in (C). Bars represent the mean. p values were calculated using Tukey’s multiple comparisons test following a one-way ANOVA.*p < 0.05, **p < 0.01, ***p < 0.001, ****p < 0.0001; ns, not significant.

We next tested the relationship between the EGL-8 and macroautophagy pathways genetically. Loss of either *egl-8* or *atg-4.1* improved the recovery of *ire-1* mutants after 5 days of arrest, and combined loss of both genes improved recovery further (Fig. 4B). This additive suppression suggests that EGL-8 acts independently of the macroautophagy pathway.

To test whether *egl-8* affects autophagic trafficking more broadly, we examined SQST-1/p62 as a reporter of autophagic cargo clearance. SQST-1/p62 is incorporated into autophagosomes with its associated cargo and degraded following autophagosome-lysosome fusion, causing it to accumulate when autophagic clearance is impaired.^33^ SQST-1::GFP abundance was indistinguishable between wild-type and *egl-8* animals, and loss of *egl-8* did not alter the strong accumulation observed in *atg-3* mutants (Fig. 4C, 4D). Bulk autophagic clearance of SQST-1 therefore remains intact in *egl-8* mutants, although cargo-specific or tissue-specific effects are not excluded.

Together, these findings identify EGL-8/DAG signaling as a promoter of PTLA that is separable from core macroautophagy.

### Loss of *egl-8* reduces lysosomal damage after re-feeding in *ire-1* mutants

Having established that EGL-8 regulates PTLA independently of macroautophagy, we next asked whether it might influence lysosomal state during recovery from prolonged arrest. Lysosomes become progressively damaged during L1 arrest, and IRE-1 is required after re-feeding to reduce this damage and restore lysosomal function.^15^

Lysosomal function is closely linked to developmental re-entry. mTORC1 is recruited and activated at the lysosomal surface in response to nutrients,^16^ and previous work showed that animals lacking IRE-1 or XBP-1 fail to restore lysosomal function after prolonged arrest despite ingesting food normally.^15^ These observations raised the possibility that EGL-8 might influence lysosomal state after re-feeding, either by limiting continued damage or by facilitating the resolution of damage accumulated during arrest.

Galectins bind lumenal glycans that become exposed to the cytoplasm when lysosomal membranes are damaged, allowing Galectin3 recruitment to serve as a reporter of lysosomal membrane damage.^34^ We arrested animals co-expressing 3xFLAG::mAG::Galectin3 and the lysosomal lumenal marker NUC-1::mCherry for 5 days, re-fed them for 12 hours, and quantified Galectin3 puncta in the hypodermis relative to NUC-1::mCherry-marked lysosomes (Fig. 5A). In arrested animals, normalized Galectin3 puncta was similar between wild type and *ire-1* mutants and modestly lower in *egl-8* mutants (Fig. 5B). After re-feeding, normalized Galectin3 puncta decreased in wild type, *egl-8*, and *ire-1;egl-8* animals, but not in *ire-1* mutants (Fig. 5B).

**Figure 5.**
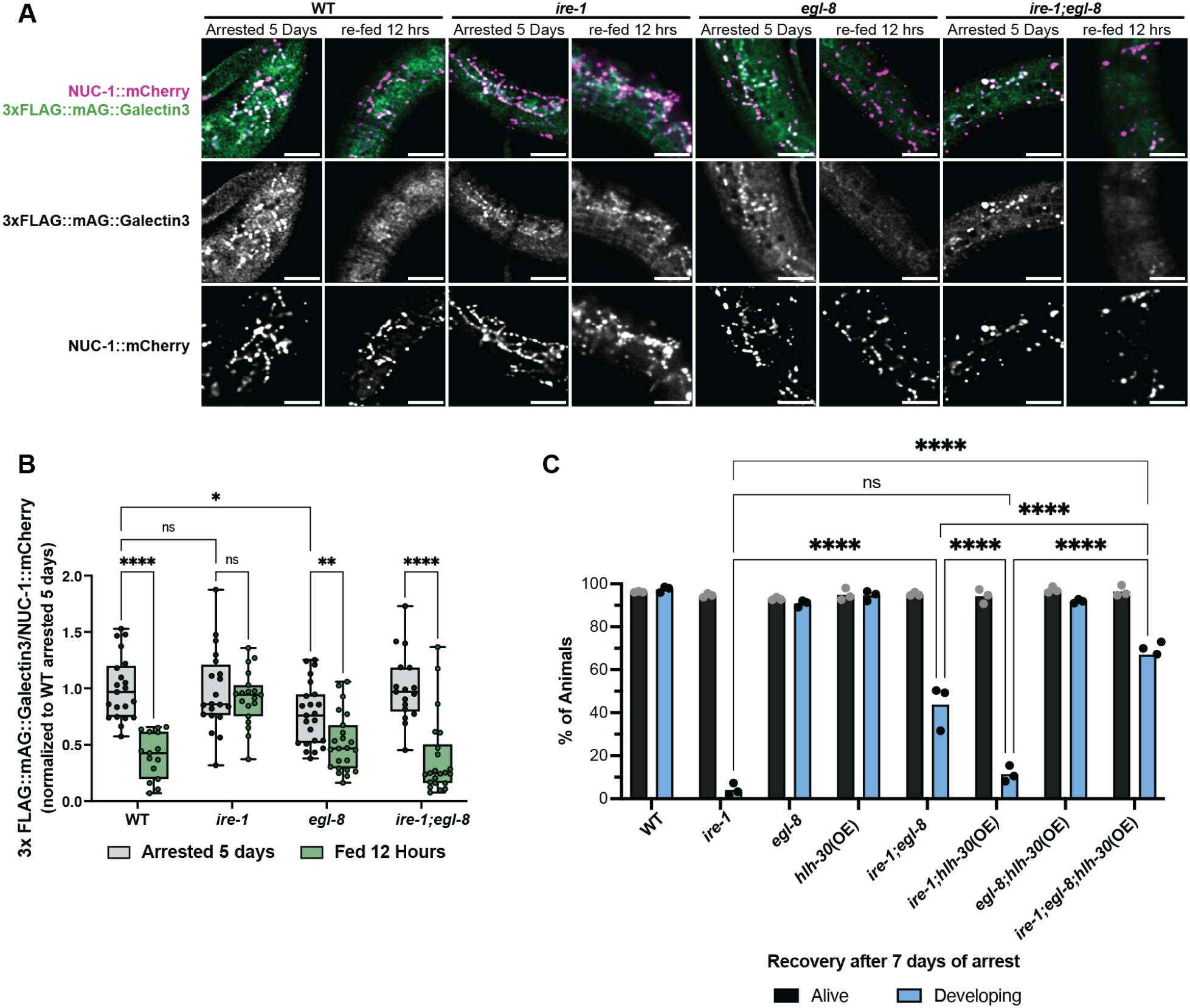
Loss of *egl-8* permits the resolution of lysosomal membrane damage in re-fed *ire-1* mutants. (A) Wild type, *ire-1(zc14)*, *egl-8(e2917)*, and *ire-1(zc14);egl-8(e2917)* animals expressing NUC-1::mCherry and 3xFLAG::mAG::Galectin3 were subjected to L1 arrest for 5 days and imaged while arrested or after 12 hrs of feeding. Scale bars, 5 μm. (B) Quantification of 3xFLAG::mAG::Galectin3 puncta relative to the number of NUC-1::mCherry-marked lysosomes (normalized Galectin3 puncta) in animals treated as in (A). Bars represent the mean. p values were calculated using Tukey’s multiple comparisons test following a two-way ANOVA. (C) Wild type, *ire-1(zc14)*, *ire-1(zc14);sqIs17*, *ire-1(zc14);egl-8(e2917)*, and *ire-1(zc14);egl-8(e2917);sqIs17* animals were subjected to L1 arrest for 7 days, re-fed, and assessed for viability and development. Points represent individual biological replicates (n = 3) and bars represent the mean. p values were calculated using Tukey’s multiple comparisons test following a two-way ANOVA. *p < 0.05, **p < 0.01, ***p < 0.001, ****p < 0.0001; ns, not significant

Loss of *egl-8* therefore permits a reduction in Galectin3-marked lysosomal damage after re-feeding in the absence of IRE-1. This distinguishes *egl-8* from macroautophagy suppressors of *ire-1* PTLA, which act during arrest to limit the accumulation of lysosomal damage.^15^ Instead, loss of *egl-8* may limit further damage after re-feeding or facilitate the repair, clearance, or replacement of damaged lysosomes.

Finally, we asked whether increasing lysosomal capacity could further enhance the recovery conferred by loss of *egl-8*. HLH-30, the *C. elegans* ortholog of TFEB/TFE3, promotes lysosomal biogenesis,^35^ and its overexpression improves recovery from prolonged L1 arrest when combined with reduced macroautophagy while providing little benefit on its own.^15^ After 7 days of arrest, *hlh-30*(OE) did not significantly improve the recovery of *ire-1* mutants, whereas *ire-1;egl-8;hlh-30*(OE) animals recovered substantially better than *ire-1;egl-8* animals (Fig. 5C). Increasing HLH-30 activity therefore provides an additional benefit to developmental recovery when EGL-8 signaling is reduced.

Together, these findings indicate that loss of *egl-8* permits the resolution of lysosomal membrane damage after re-feeding despite the absence of IRE-1, and that increasing HLH-30 activity further enhances developmental recovery. These observations link EGL-8/DAG signaling to lysosomal homeostasis through a pathway that is separable from core macroautophagy.

## Discussion

Previous work identified lysosomal function as a conserved determinant of reversible quiescence in *C. elegans* and mammalian cells. In this model, macroautophagy and IRE-1/XBP-1 act on opposite sides of lysosomal homeostasis; macroautophagy contributes to lysosomal damage during quiescence, whereas IRE-1/XBP-1 is required during reactivation to restore lysosomal function and support growth. Here, we identify neuronal DAG signaling as a third regulator of this system. EGL-8/DAG signaling acts through PKC-1 and UNC-13 to promote PTLA, and neuronal EGL-8 expression is sufficient to reduce developmental recovery when IRE-1 is absent. Although this pathway is separable from macroautophagy, loss of *egl-8* permits a reduction in lysosomal membrane damage after re-feeding in *ire-1* mutants. These findings extend the regulation of quiescence beyond the arrested cell, identifying terminally differentiated neurons as regulators of whether prolonged quiescence remains reversible in a cell non-autonomous manner.

EGL-8 has been studied primarily for its roles in neuronal signaling, where PLCβ-mediated production of DAG regulates neurotransmission and behavior through effectors including PKC-1 and UNC-13.^21^ EGL-8 has also been linked to mTORC1 regulation in adult animals, where reduced EGL-8 activity lowers mTORC1 signaling through RAGA-1.^36^ Whether EGL-8 also influences nutrient-responsive mTORC1 reactivation following prolonged arrest remains to be determined. Our findings extend the role of EGL-8 signaling to the regulation of developmental competence: the same downstream effectors that mediate neuronal DAG signaling contribute to PTLA.

Quiescent-cell reactivation is typically considered in terms of mechanisms intrinsic to the arrested cell or signals arising from its local niche. Our findings add another level of regulation in which a differentiated tissue influences whether prolonged quiescence remains reversible. During L1 arrest, postembryonic progenitors remain quiescent while the nervous system remains differentiated and functional, allowing neuronal state to influence the capacity of those cells to reactivate when nutrients return. Neuronal regulation of quiescent stem cells has been described in mammalian contexts,^6,7^ where neuronal inputs can help maintain cells in a quiescent state. Our results extend this concept by showing that neuronal signaling can also progressively restrict the capacity of quiescent cells to reactivate after prolonged arrest. In this context, EGL-8/DAG signaling reinforces the arrested state and limits developmental re-entry after re-feeding.

How neuronal EGL-8/DAG signaling is communicated to the cells that ultimately fail to reactivate remains unclear. The requirement for UNC-13 and PKC-1, together with the lack of PMA resistance in *unc-31* mutants, is most consistent with a role for synaptic transmission rather than an obligatory UNC-31-dependent dense-core vesicle pathway. However, the identity of the relevant neuronal signal, the neurons that produce it, and the tissue in which it is received remain unknown. The quiescent progenitors themselves may be direct targets, but neuronal signaling could also act through an intermediate tissue that alters the physiological state required for developmental re-entry. Identifying this signal and its receiving tissue will be important for understanding how information encoded in the nervous system is translated into a change in quiescence reversibility of non-neuronal cells.

The convergence of EGL-8 signaling on lysosomal recovery may in part reflect the conditions under which this pathway was identified. *egl-8* was recovered in a screen for suppressors of *ire-1* PTLA, which may have specifically selected for pathways capable of restoring developmental recovery when IRE-1-dependent lysosomal recovery is compromised. It therefore remains unclear whether lysosomal regulation is a general feature of neuronal control of quiescence or is particularly important in the absence of IRE-1. Nevertheless, cell-nonautonomous regulation of lysosomal function by the nervous system has precedent.^37^ In *C. elegans*, neuronal XBP-1s increases lysosomal gene expression, acidification, and protease activity in the intestine,^38,39^ demonstrating that neuronal state can regulate lysosomal function in a distant tissue. More broadly, neuronal circuits can regulate peripheral autophagy and metabolic responses in mammals.^40^ It will therefore be interesting to determine whether neuronal regulation of lysosomal function is a conserved mechanism for controlling quiescent-cell state, and whether lysosomes provide a common point at which organismal signals influence the capacity of quiescent cells to reactivate.

## Methods

### Lead contact

Further information and requests for resources and reagents should be directed to and will be fulfilled by the lead contact, Dr. Andrew Dillin.

### Materials availability

All *C. elegans* strains used in this study are available by direct request to the lead contact, Dr. Andrew Dillin.

### Data and code availability

All data reported in this paper will be shared by the lead contact upon request.

### *C. elegans* strains and maintenance

*C. elegans* strains were maintained at 20°C on standard nematode growth medium (NGM) plates seeded with *Escherichia coli* OP50.^41^ Bristol N2 was used as the wild-type strain. All strains used in this study are listed in Table S1.

### L1 arrest and developmental recovery assays

Gravid adults were washed from plates in M9 buffer and dissolved in 1.5% sodium hypochlorite with 645 mM KOH for approximately 5 min. Embryos were washed five times in M9 and resuspended at 5–7 embryos/µL in S-basal medium (5.85 g/L NaCl, 1 g/L K₂HPO₄, 6 g/L KH₂PO₄, 5 mg/L cholesterol from a 5 mg/mL stock in ethanol). Day 1 of arrest was defined as 24 h after embryo isolation. Animals were held in S-basal without food at 20°C unless otherwise indicated.

At each time point, 150–300 animals per condition were spotted onto OP50-seeded NGM plates. Animals showing no spontaneous or touch-evoked movement were scored as dead. Animals reaching at least the L3/L4 stage were counted and removed from plates 3–5 days after plating.

### PMA Assays

PMA (Sigma-Aldrich, P8139) was dissolved in DMSO at 1 mg/mL and stored at −20°C in the dark. PMA, or an equivalent volume of DMSO, was added to freshly isolated embryos in S-basal to the indicated final concentration; 100 ng/mL (162 nM) corresponds to 0.01% DMSO (v/v). Medium was not replaced during arrest.

To assess food intake, arrested animals were transferred to NGM plates seeded with OP50::RFP and imaged 8 h later.

### Microscopy and Image acquisition

Larvae were collected by centrifugation at 1,500 g for 30 s, fixed in 4% paraformaldehyde in PBS for 20 min at 20°C with gentle rotation, washed five times in PBS, and sealed under #1.5 coverslips.

Widefield images were acquired on an Axio Observer.Z1/7 with a 20×/0.8 NA air objective, using an Axiocam 712 for cki-1p::GFP and body size and an Axiocam 506 for food intake. GFP was excited at 475 nm with emission collected at 501–527 nm; mCherry was imaged through a 43 HE DsRed filter set. Brightfield images were acquired at identical magnification.

SQST-1::GFP, 3xFLAG::mAG::Galectin3 and NUC-1::mCherry were acquired on an LSM900 with Airyscan2 using a 63×/1.4 NA oil objective. mAG and GFP were excited at 488 nm with emission collected at 490–515 nm; NUC-1::mCherry at 561 nm with emission at 600–700 nm. Z stacks were processed with Airyscan filtering at strength 1.0, then deconvolved in Zen 3.1 using the Fast Iterative algorithm.

For display, images were adjusted linearly and identically across all conditions within an experiment.

### Measurement of postembryonic growth

Animals arrested for 1 or 7 days were imaged immediately before re-feeding or 24 h after transfer to food. Animal outlines were segmented in Fiji and body area was measured in µm² from the calibrated image scale.

### Image analysis

Image analysis was performed in Fiji/ImageJ (version 2.16).

3xFLAG::mAG::Galectin3 puncta and NUC-1::mCherry-marked lysosomes were counted using the 3D Objects Counter plugin^42^ as previously described,^15^ and the number of Galectin3 puncta in each animal was expressed relative to the number of NUC-1::mCherry-marked lysosomes in the same animal (normalized Galectin3 puncta). SQST-1::GFP abundance was measured as the integrated density of GFP signal per animal.

cki-1p::GFP enrichment was calculated per animal as the ratio of maximum to mean fluorescence intensity within the animal outline, each corrected by subtracting the mean background intensity: (ROI maximum − background mean) / (ROI mean − background mean).

### Neuronal egl-8 expression and array competition assay

The *egl-8* coding sequence was cloned downstream of the *rgef-1* promoter, followed by an SL2 trans-splicing sequence and mCherry, to generate *rgef-1*p::*egl-8*::SL2::mCherry. The plasmid was injected to generate an extrachromosomal array; lines were maintained by selecting mCherry-positive animals each generation.

Array-positive animals were enriched from approximately 10,000 gravid adults by large-particle flow cytometry (COPAS Biosorter, Union Biometrica) then bleached and arrested as above. At each time point, approximately 1,000 arrested L1s were plated on OP50-seeded NGM plates; the day 0 time point came from embryos plated immediately after bleaching.

After 3 days of recovery, animals were analyzed by COPAS. Developmental stage was assigned by time-of-flight and extinction gates, with animals at or beyond L3 scored as developed, and array status by the red fluorescence. The proportion of array-positive animals among developed animals was normalized to that of the starting population.

### Quantification and statistical analysis

Statistical analyses were performed in GraphPad Prism v11. Comparisons involving genotype and treatment or arrest/re-feeding condition were analyzed by two-way ANOVA; comparisons among genotypes at a single timepoint were analyzed by one-way ANOVA. Post hoc multiple comparisons tests, the unit of replication, and the number of replicates are indicated in the corresponding figure legends. Bars represent the mean, and significance was defined as *p* < 0.05.

## Acknowledgments

Some strains were provided by the *Caenorhabditis* Genetics Center (CGC), which is funded by the NIH Office of Research Infrastructure Programs (P40 OD010440). The *xbp-1(tm2482)* allele was provided by the National BioResource Project (Japan). We thank the Shapira lab (UC Berkeley) for the OP50::RFP strain.

We thank all members of the Dillin lab for discussion and technical assistance. K.W. was supported by the Berkeley Stem Cell Center’s NIH Stem Cell Biological Engineering Training Program (T32 GM098218), a fellowship from the National Science Foundation, and a UC-HBCU Fellowship. A.M. was supported by a fellowship from the Damon Runyon Cancer Research Foundation, and A.D. is an investigator of the Howard Hughes Medical Institute. N.R.G. is an HHMI fellow of the Jane Coffin Childs Memorial Fund.

## Author Contributions

Conceptualization: K.W. and A.D. Methodology: H.Y.L., A.M., K.Z., and N.R.G. Investigation: K.W., A.M., H.Y.L., J.D., N.R.G., K.Z., and A.D. Formal analysis: K.W. and A.M. Resources: L.J. and H.L. Writing – Original Draft: K.W. Writing – Review & Editing: K.W., A.M., N.R.G., and A.D. Visualization: K.W. Funding Acquisition: K.W. and A.D. Supervision: A.D.

---

**Figure S1.**
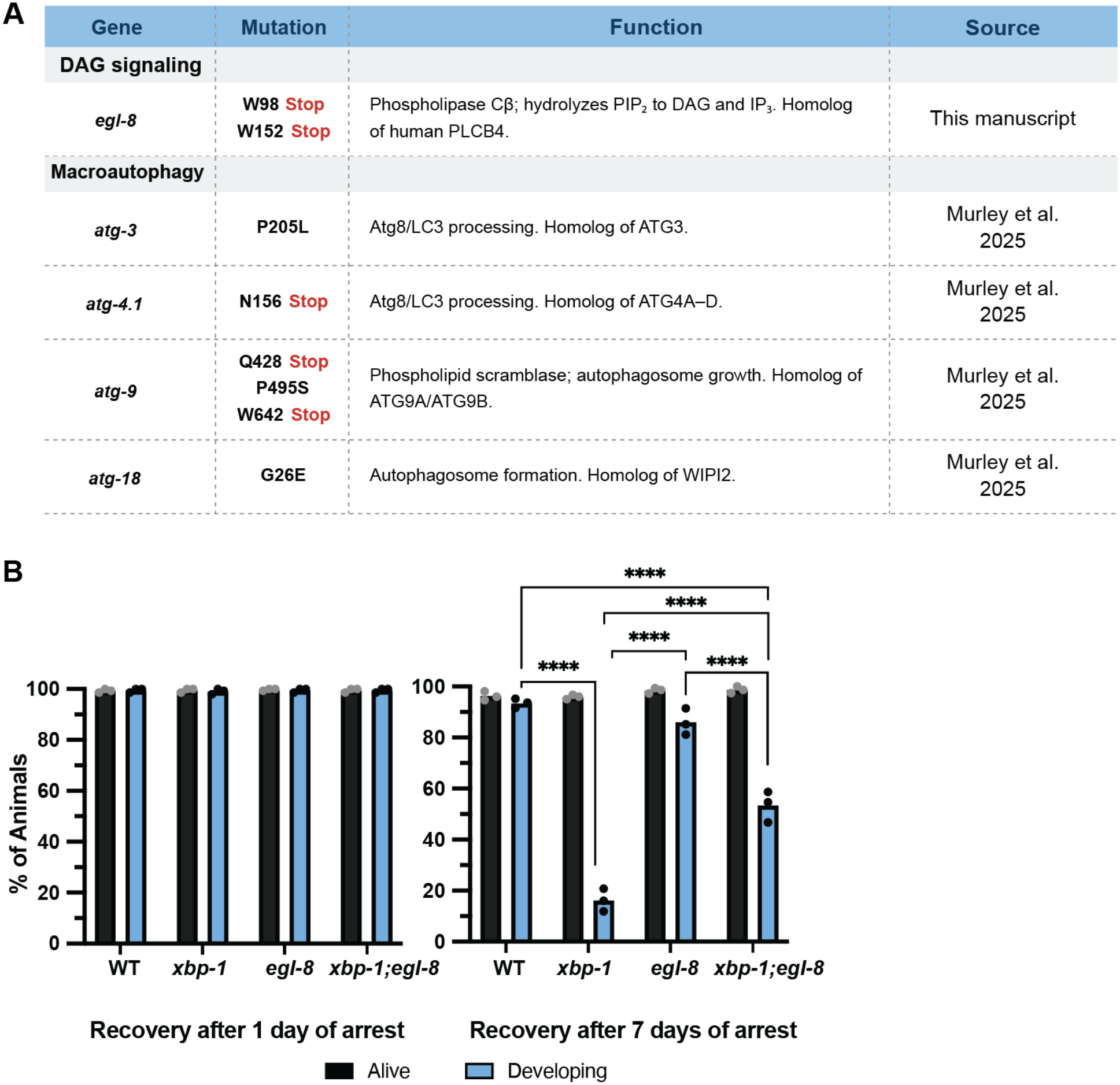
Suppressors of *ire-1* PTLA recovered in a forward genetic screen, related to Figure 1. (A) Alleles recovered in the forward genetic screen for suppressors of *ire-1(zc14)* PTLA, with the mutation identified, gene function, and source. (B) Wild type, *xbp-1(tm2482)*, *egl-8(e2917)*, and *xbp-1(tm2482);egl-8(e2917)* animals were subjected to L1 arrest for 1 or 7 days, re-fed, and assessed for viability and development as described in Methods. Points represent individual biological replicates (n = 3) and bars represent the mean. p values were calculated within each timepoint using Šídák’s multiple comparisons test following a two-way ANOVA. *p < 0.05, **p < 0.01, ***p < 0.001, ****p < 0.0001; ns, not significant.

**Figure S2.**
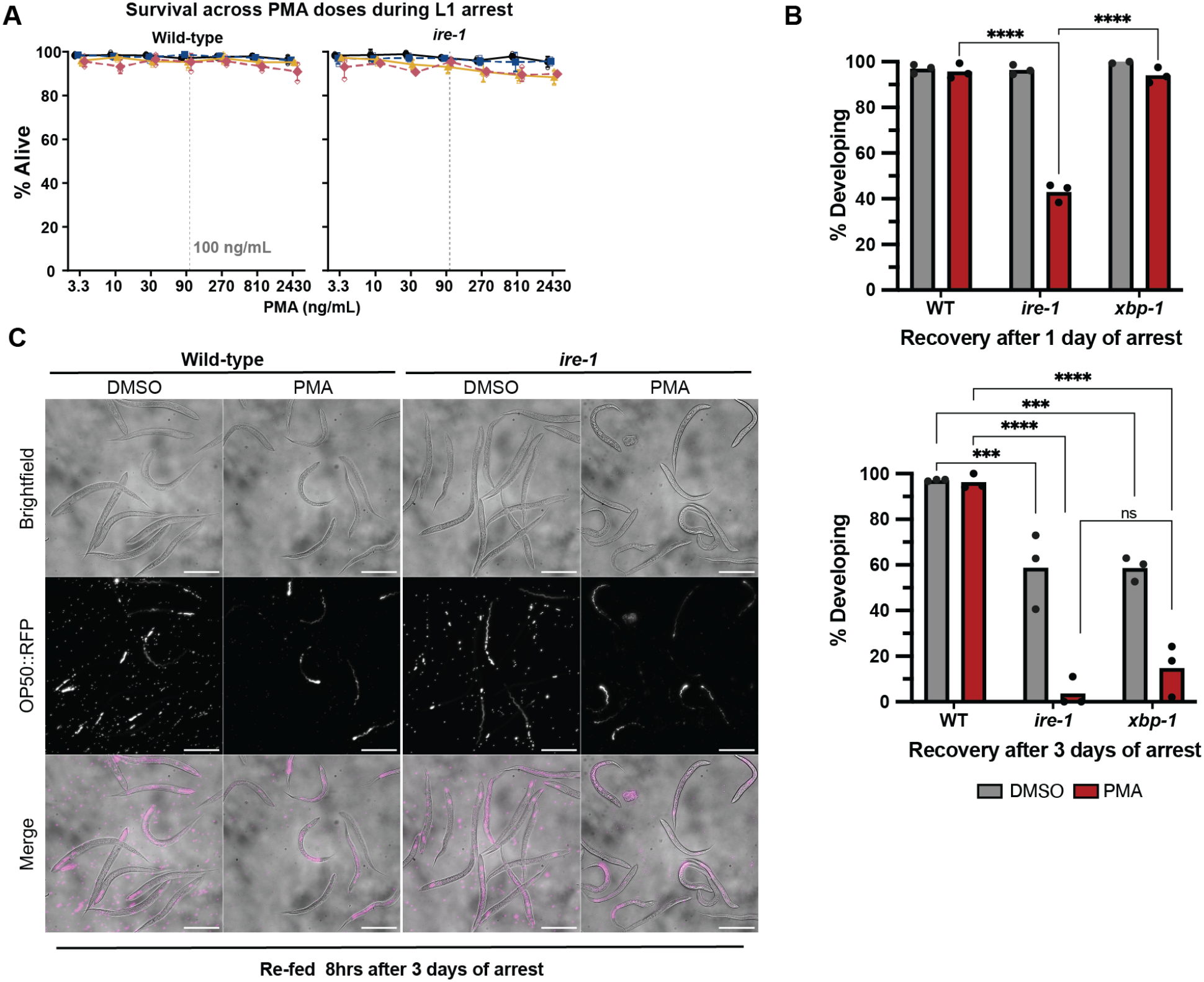
PMA does not affect survival or feeding, and *xbp-1* mutants are PMA sensitive, related to Figure 2. (A) Wild type and *ire-1(zc14)* animals were subjected to L1 arrest for 1, 3, 5, or 7 days in the presence of the indicated concentrations of PMA, re-fed, and assessed for viability. (B) Wild type, *ire-1(zc14)*, and *xbp-1(tm2482)* animals were subjected to L1 arrest for 1 or 3 days in the presence of 100 ng/mL PMA or DMSO vehicle, re-fed, and assessed for development. (C) Wild type and *ire-1(zc14)* animals were subjected to L1 arrest for 3 days in the presence of 100 ng/mL PMA or DMSO vehicle, then re-fed OP50 expressing RFP for 8 hrs and imaged. Scale bars, 50 μm. For (A) and (B), points represent individual biological replicates (n = 3) and bars represent the mean. p values were calculated within each timepoint using Šídák’s multiple comparisons test following a two-way ANOVA. *p < 0.05, **p < 0.01, ***p < 0.001, ****p < 0.0001; ns, not significant.

**Figure S3.**
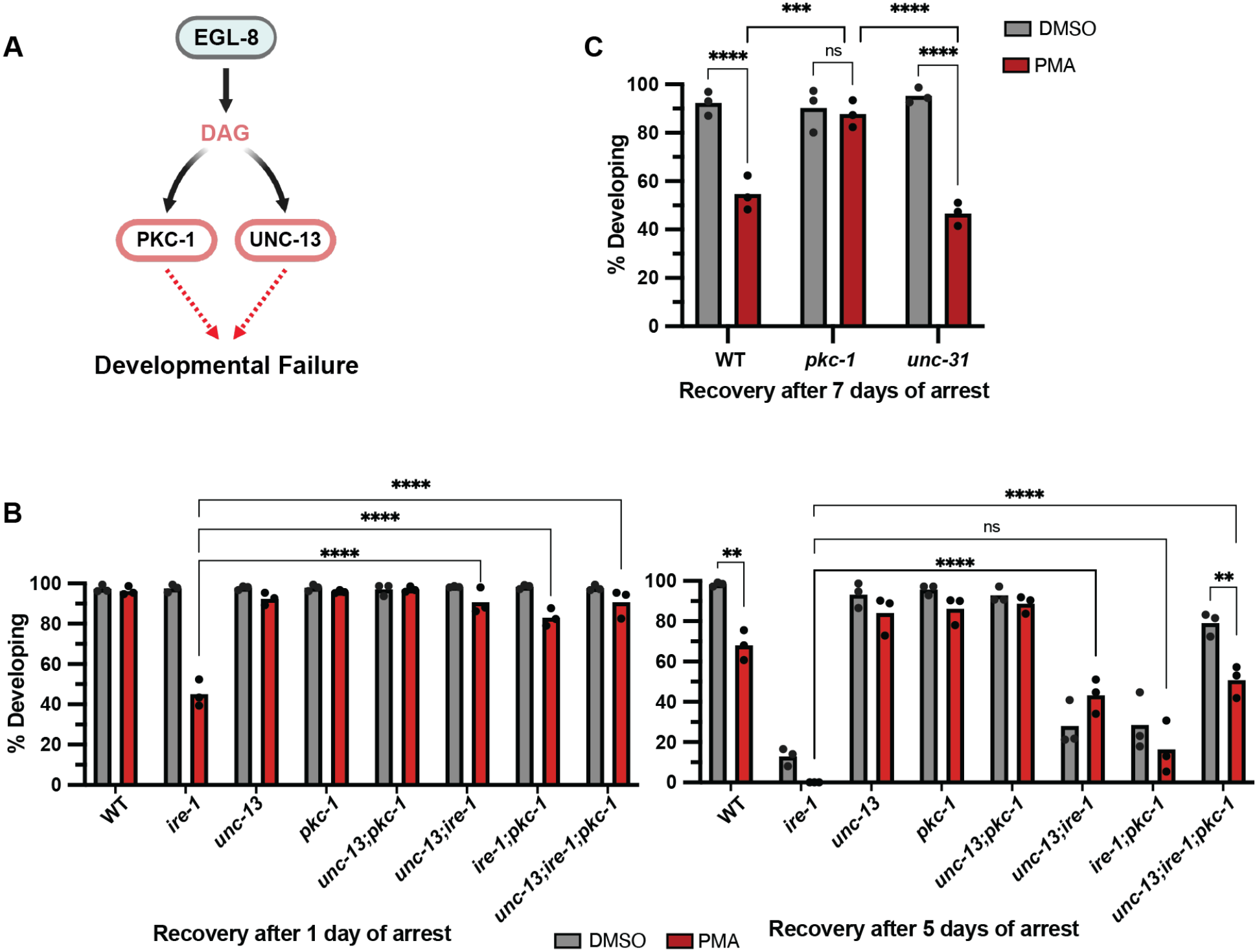
DAG effectors and secretory requirements for PMA-induced developmental failure, related to Figure 3. (A) Schematic of DAG signaling downstream of EGL-8 through the C1-domain effectors PKC-1 and UNC-13. Created in BioRender. Wickham, K. (2026). https://BioRender.com/4s0u6ag (B) Wild type, *pkc-1(ok563)*, and *unc-31(e928)* animals were subjected to L1 arrest for 7 days in the presence of 100 ng/mL PMA or DMSO vehicle, re-fed, and assessed for development. (C) Wild type, *ire-1(zc14)*, *unc-13(s69)*, *pkc-1(ok563)*, *unc-13(s69);pkc-1(ok563)*, *unc-13(s69);ire-1(zc14)*, *ire-1(zc14);pkc-1(ok563)*, and *unc-13(s69);ire-1(zc14);pkc-1(ok563)* animals were subjected to L1 arrest for 1 or 5 days in the presence of 100 ng/mL PMA or DMSO vehicle, re-fed, and assessed for development. For (B) and (C), points represent individual biological replicates (n = 3) and bars represent the mean. p values were calculated within each timepoint using Šídák’s multiple comparisons test following a two-way ANOVA. *p < 0.05, **p < 0.01, ***p < 0.001, ****p < 0.0001; ns, not significant.

**Table S1.** *C. elegans* strains used in this study.

| **Strain** | **Source** | **Identifier** |
|---|---|---|
| *C. elegans*: Wild-type Bristol N2 | Caenorhabditis Genetics Center | N2; RRID:WB-STRAIN:WBStrain00000001 |
| *C. elegans*: *ire-1(zc14)*II; *zcIs4* V | Caenorhabditis Genetics Center | SJ30; RRID:WB-STRAIN:WBStrain00034062 |
| *C. elegans*: *ire-1(zc14)*II backcrossed 8x to N2 | Murley et al., 2025 | AGD2717 |
| *C. elegans*: *egl-8(md1971)*V | Caenorhabditis Genetics Center | RM2221; RRID:WB-STRAIN:WBStrain00033391 |
| *C. elegans*: *egl-8(e2917)*V | Caenorhabditis Genetics Center | CB6614; RRID:WB-STRAIN:WBStrain00004701 |
| *C. elegans*: *ire-1(zc14)*II; *egl-8(md1971)*V | This study | AGD3164 |
| *C. elegans*: *ire-1(zc14)*II; *egl-8(e2917)*V | This study | AGD3070 |
| *C. elegans*: *xbp-1(tm2482)*III backcrossed 6x to WT N2 | Murley et al., 2025 | AGD2719 |
| *C. elegans*: *itr-1(sa73)*IV | Caenorhabditis Genetics Center | JT73; RRID:WB-STRAIN:WBStrain00022778 |
| *C. elegans*: *ire-1(zc14)*II; *itr-1(sa73)*IV | This study | AGD3534 |
| *C. elegans*: *dgk-1(sy428)*X | Caenorhabditis Genetics Center | PS2627; RRID:WB-STRAIN:WBStrain00030867 |
| *C. elegans*: *unc-13(s69)*I | Caenorhabditis Genetics Center | EG9631; RRID:WB-STRAIN:WBStrain00007104 |
| *C. elegans*: *unc-31(e928)*IV | Caenorhabditis Genetics Center | CB928; RRID:WB-STRAIN:WBStrain00004215 |
| *C. elegans*: *pkc-1(ok563)*V | Caenorhabditis Genetics Center | RB781; RRID:WB-STRAIN:WBStrain00031494 |
| *C. elegans*: *ire-1(zc14)*II; *pkc-1(ok563)*V | This study | AGD3661 |
| *C. elegans*: *unc-13(s69)*I; *ire-1(zc14)*II | This study | AGD4388 |
| *C. elegans*: *unc-13(s69)*I; *pkc-1(ok563)*V | This study | AGD4389 |
| *C. elegans*: *unc-13(s69)*I; *ire-1(zc14)*II; *pkc-1(ok563)*V | This study | AGD4390 |
| *C. elegans*: *atg-4.1(bp501)*I | Caenorhabditis Genetics Center | HZ1685; RRID:WB-STRAIN:WBStrain00021536 |
| *C. elegans*: *atg-4.1(bp501)*I; *ire-1(zc14)*II | This study | AGD3067 |
| *C. elegans*: *atg-4.1(bp501)*I; *ire-1(zc14)*II; *egl-8(e2917)*V | This study | AGD3359 |
| *C. elegans*: *atg-4.1(bp501)*I; *egl-8(e2917)*V | This study | AGD3360 |
| *C. elegans*: *atg-9(bp564)*V backcrossed 6x to N2 | Murley et al., 2025 | AGD3165 |
| *C. elegans*: *atg-3(bp412)*IV | Backcrossed from CGC HZ1684 | AGD3365 |
| *C. elegans*: *ire-1(zc14)*II; *atg-3(bp412)*IV; *egl-8(e2917)*V | This study | AGD3357 |
| *C. elegans*: *atg-3(bp412)*IV; *egl-8(e2917)*V | This study | AGD3358 |
| *C. elegans*: *bpIs151[sqst-1p::sqst-1::GFP + unc-76(+)]*IV | Murley et al., 2025 | AGD3214 |
| *C. elegans*: *atg-3(bp412)*IV; *bpIs151[sqst-1p::sqst-1::GFP + unc-76(+)]*IV | This study | AGD3210 |
| *C. elegans*: *egl-8(e2917)*V; *bpIs151[sqst-1p::sqst-1::GFP + unc-76(+)]*IV | This study | AGD3828 |
| *C. elegans*: *atg-3(bp412)*IV; *egl-8(e2917)*V; *bpIs151[sqst-1p::sqst-1::GFP + unc-76(+)]*IV | This study | AGD3829 |
| *C. elegans*: *dpy-20(e1282)*IV; *maIs113[cki-1::GFP + dpy-20(+)]* | Caenorhabditis Genetics Center | VT825; RRID:WB-STRAIN:WBStrain00040221 |
| *C. elegans*: *wbmIs76[uth322[eft-3p::3xFLAG∷mAG::hsLGALS3::unc-54 3'UTR]]*IV; *qxIs257[ced-1p::nuc-1::mCherry + unc-76(+)]* | Murley et al., 2025 | AGD3971 |
| *C. elegans*: *wbmIs76[uth322[eft-3p::3xFLAG∷mAG::hsLGALS3::unc-54 3'UTR]]*IV; *qxIs257[ced-1p::nuc-1::mCherry + unc-76(+)]*; *ire-1(zc14)*II | Murley et al., 2025 | AGD3972 |
| *C. elegans*: *wbmIs76[uth322[eft-3p::3xFLAG∷mAG::hsLGALS3::unc-54 3'UTR]]*IV; *qxIs257[ced-1p::nuc-1::mCherry + unc-76(+)]*; *egl-8(md1971)*V | This study | AGD4080 |
| *C. elegans*: *wbmIs76[uth322[eft-3p::3xFLAG∷mAG::hsLGALS3::unc-54 3'UTR]]*IV; *qxIs257[ced-1p::nuc-1::mCherry + unc-76(+)]*; *ire-1(zc14)*II; *egl-8(e2917)*V | This study | AGD4391 |
| *C. elegans*: *sqIs17[hlh-30p::hlh-30::GFP + rol-6(su1006)]* backcrossed 8x to N2 | Murley et al., 2025 | AGD3037 |
| *C. elegans*: *ire-1(zc14)*II; *sqIs17[hlh-30p::hlh-30::GFP + rol-6(su1006)]* | Murley et al., 2025 | AGD1336 |
| *C. elegans*: *egl-8(e2917)*V; *sqIs17[hlh-30p::hlh-30::GFP + rol-6(su1006)]* | This study | AGD3786 |
| *C. elegans*: *ire-1(zc14)*II; *egl-8(e2917)*V; *sqIs17[hlh-30p::hlh-30::GFP + rol-6(su1006)]* | This study | AGD3785 |
| *C. elegans*: *uthEx1111[rgef-1p::egl-8::SL2::mCherry]* | This study | AGD4392 |
| *C. elegans*: *egl-8(md1971)*V; *uthEx1111[rgef-1p::egl-8::SL2::mCherry]* | This study | AGD4394 |
| *C. elegans*: *ire-1(zc14)*II; *egl-8(md1971)*V; *uthEx1111[rgef-1p::egl-8::SL2::mCherry]* | This study | AGD4395 |

